# Somatic variants in a pig model of early autosomal dominant polycystic kidney disease

**DOI:** 10.64898/2026.12.07.772099

**Authors:** Alan S. L. Yu, Darren Wallace, Rachel Griffard-Smith, Stephen C. Parnell, Christopher J. Ward, Brian Bishop, Christopher S. Rogers, Dong Pei

**Affiliations:** Division of Nephrology, Department of Internal Medicine, University of Kansas Medical Center, Kansas City, KS 66160, United States; Jared Grantham Kidney Institute, University of Kansas Medical Center, Kansas City, KS 66160, United States; Kansas Institute of Precision Medicine, University of Kansas Medical Center, Kansas City, KS 66160, United States; Department of Biostatistics & Data Science, University of Kansas Medical Center, Kansas City, KS 66160, United States; Department of Biochemistry, University of Kansas Medical Center, Kansas City, KS 66160, United States; Exemplar Genetics, Coralville, IA 52241, United States

**Keywords:** PKD1, polycystin, genome sequence, somatic mutation

## Abstract

Autosomal dominant polycystic kidney disease (ADPKD) is caused by heterozygous loss-of-function mutations in the *PKD1* and *PKD2* genes. The pathogenesis of kidney cysts has been attributed to a “two-hit” mechanism in which somatic mutation of the PKD gene leads to a cellular recessive state and clonal proliferation. However, the only available evidence has been obtained from bulk sequencing of kidney cysts in older patients with end-stage kidney disease. Rodent polycystic kidney disease models are germline autosomal recessive and therefore uninformative. In this study, pigs heterozygous for a loss-of-function *Pkd1* allele were generated by gene targeting and somatic cell nuclear transfer, and shown to develop ADPKD. To test the two-hit hypothesis, kidneys from 3 pigs were harvested at 6–8 months of age. Cells were isolated from cysts and control, non-cystic tissue samples for single cell genomic DNA sequencing of the *Pkd1* and *Pkd2* genes. None of the cysts were clonal and no somatic driver mutations in *Pkd1* or *Pkd2* were found. However, 11 likely pathogenic short somatic variants and one large deletion were found in multiple cyst and non-cystic samples at low frequency, suggestive of somatic mosaicism. Our findings provide evidence against a two-hit mechanism for ADPKD.

## INTRODUCTION

Autosomal dominant polycystic kidney disease (ADPKD) is a rare, inherited disease caused by heterozygous loss-of-function mutations in the *PKD1* and *PKD2* genes, which encode polycystin-1 and -2, respectively. The major complication is development of fluid-filled cysts in the kidney that cause progressively enlargement, leading to decline in kidney function and end-stage kidney disease (ESKD). It has been estimated that only ∼10% of the roughly 1 million nephrons in each kidney ever become cystic in ADPKD, even though every cell carries the inherited mutation^1^. The pathogenesis of these cysts is incompletely understood. A “two-hit” mechanism has been proposed to drive cyst growth, but this remains controversial^2^. In this model, germline mutation of one allele of *PKD1* or *PKD2* constitutes the first hit. The second hit is postulated to be a random somatic mutation that inactivates the other allele, triggering abnormal clonal proliferation of kidney tubule epithelial cells and cyst formation. Indeed both loss of heterozygosity^3,4^ and somatic short mutations^5,6^ in *PKD1* and *2* have been observed in kidney cysts of patients. Conversely, the “dosage” hypothesis proposes that the other *PKD* allele may be genetically intact, but that polycystin-1 expression is reduced below a critical threshold for normal cellular differentiation, leading to the PKD cellular phenotype.

Importantly, mouse models with heterozygous mutations in the *Pkd* genes do not develop renal cysts, or just minimal cystic disease at late stage^7^, limiting their use to understand genetic events that initiate cysts. The only human ADPKD kidneys available for this type of analysis have been from discarded nephrectomy specimens, generally obtained at, or close to, ESKD. At this stage, there are numerous cellular changes that are not specific to cystogenesis, but rather are a secondary consequence of chronic kidney disease. Moreover, there is increasing recognition that cumulative acquisition of multiple somatic variants throughout the genome (i.e., somatic mosaicism) is remarkably common, a normal part of aging^8,9^, and can occur at particularly high rates in certain cell types, such as renal proximal tubule cells^10^. Furthermore, in end-stage ADPKD kidneys the normal kidney parenchyme is almost completely replaced by cysts, so that non-cystic control tissue is not available for comparison. Finally, identification of true variants in the *PKD1* gene in humans is confounded by the existence of 6 pseudogenes that share 98% sequence identity to its first 33 exons.^11^ It is therefore unknown if somatic mutations in ADPKD occur in early disease, if all cysts are truly clonal, and if the somatic mutations that have been found are absent from non-cystic renal epithelial cells. Thus, whether these somatic mutations are *bona fide* drivers of cyst expansion or largely passenger mutations remains a major gap in knowledge.

This question is highly topical because both academic investigators and biopharmaceutical companies are actively developing therapies to target the “unaffected” *PKD1* or *PKD2* allele, for example by activating its transcription or translation{Li, 2026 #5207}, stabilizing the mRNA with antagomirs^12^, or stabilizing^13^ or enhancing the ciliary trafficking{Cao, 2026 #5208} of its protein. In addition, the recent identification of candidate extracellular ligands for polycystin-1^15–17^ raise the possibility that ligand agonists might be developed to activate residual functional polycystin protein. If most or all cysts are afflicted by a two-hit mechanism, then none of these strategies would be expected to be effective.

A major challenge in addressing this problem has been the lack of a suitable animal model in which to test this. Orthologous rodent models of polycystic kidney disease are all inherited as autosomal recessive traits. In this study, we developed a porcine model of ADPKD by introducing a cassette that leads to a null *Pkd1* allele. Heterozygous *Pkd1* mutant pigs develop renal cystic disease *in utero* that phenocopies human ADPKD. Using this novel porcine PKD model and harnessing newly developed technology for single-cell genomics, we tested the hypothesis that somatic mutations drive clonal cyst expansion in early ADPKD.

## RESULTS

### Preparation of cyst-lining cells for single cell genomic sequencing

The overall design of the study is summarized in Fig. 1A. Three *PKD1*^+/R3278C^ ^Blast^ pigs were bred for this study: two males and one female (Table 1). Because the R3278C Blast allele is functionally a null allele, these pigs served as a heterozygous model of ADPKD. By ultrasound scanning, cysts were detectable when they were approximately 3 mm in diameter with 7.7 ± 4.8 (mean ± SD) cysts per kidney at 3 months of age (Suppl. Fig. 3, 4). There was considerable heterogeneity in cyst burden between individual animals and kidneys. The estimated rate of growth in total cyst number and total cyst volume was 52% per month and 32% per month, respectively (Suppl. Table 1). Some cystic areas closely abutted each other, making it difficult to distinguish whether these constituted adjacent independent cysts or a single cyst with multiple compartments separated by septations (Suppl. Fig. 5, 6). To maximize the chance of capturing cysts that were monoclonal, we euthanized the pigs at 6–8 months of age, and selected large but minimally septated cysts for harvest. Fig. 1B shows the exterior appearance of the kidneys and the interior of the cysts after dissection. Individual cysts (1.5–2.5 cm in diameter) were digested with trypsin to isolate cyst-lining epithelial cells, yielding between 80,000 and 180,000 cells per cyst. As controls, blocks of macroscopically non-cystic kidney tissue were dissected and singulated into single cell suspensions. The germline sequence for each pig, determined by bulk DNA sequencing of tail biopsies, showed >99.99% identity between animals.

**Fig. 1.**
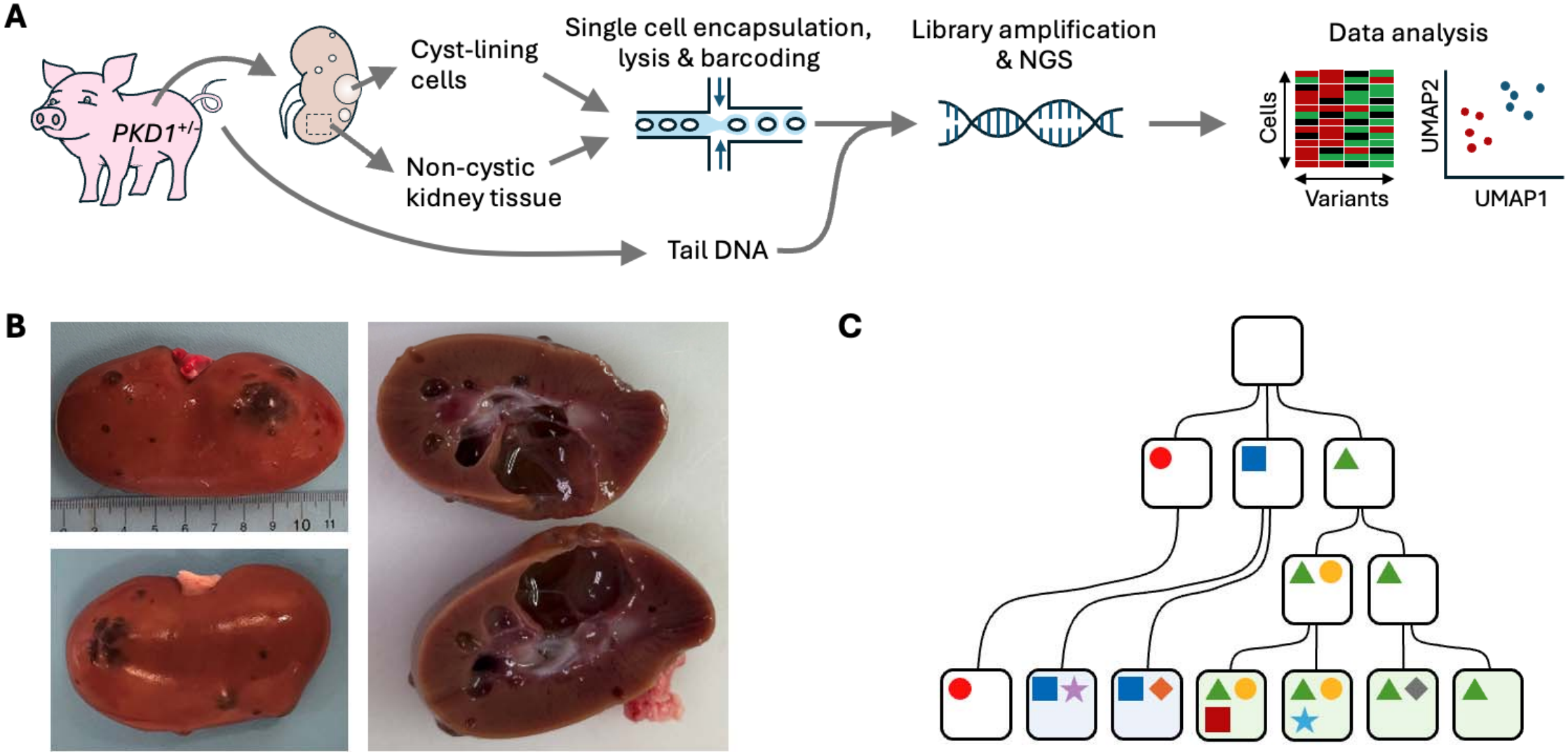
Overview of the study. **A.** Diagram showing study design. See text for details. **B.** Appearance of pig *Pkd1* kidney cysts. *Left:* Exterior of two fresh kidneys, showing multiple small and few large cysts at the cortical surface. Some of the largest cysts appear septated. *Right:* Bisected kidney to expose cyst lumen for isolation of cyst-lining epithelial cells. The largest cyst contains multiple internal partial septations. **C.** Somatic variant clustering to deduce cell populations and lineage. Diagram shows theoretical cell divisions, with sequential accumulation of somatic variants (colored symbols). The green triangle repersents a hypothetical variant that confers survival or cell proliferative advantage and expands clonally. Clustering algorithms applied to variants in the daughter cells (bottom row) detects any significant clonality.

**Table 1.** Details of PKD1 pig kidney samples and cell preparations.

| Pig ID | Sex | Age (months) | Kidney | Sample Name | Cyst diameter (mm) | Cyst morphology | Cells loaded | Viability (%) | No. of variants |
|---|---|---|---|---|---|---|---|---|---|
| B7226 | Male | 7.7 | Right | B7226_C1 | 20.58 | Irregular, possibly multicompartment | 90,755 | 72% | 128 |
|  |  |  |  | B7226_N | Non-cystic tissue |  | 98,595 | 91% |  |
| B7227 | Male | 7.9 | Right | B7227_C1 | 19.6 | Partial septation | 117,005 | 34% | 101 |
|  |  |  | Right | B7227_C2 | 16.21 | Septated | 93,100 | 73% |  |
|  |  |  | Right | B7227_C3 | 18.08 | Single spherical cyst | 80,850 | 81% |  |
| B7399 | Female | 5.9 | Left | B7399_C1 | 24.38 | Partial septation | 120,000 | 92% | 42 |
|  |  |  | Left | B7399_C2 | 15.67 | Septated | 120,000 | 91% |  |
|  |  |  |  | B7399_N | Non-cystic tissue |  | 120,000 | 86% |  |

For single cell sequencing data, the mean number of cells called in each kidney sample was 8,855 (range 1,653– 24,946; Suppl. Table 2). The genotype call for each cell was supported by a mean of 236 reads per amplicon (range 87–608; Suppl. Table 2). The mean number of variants detected in the *Pkd1* and *Pkd2* genes per pig was 40 and 50, respectively (Table 1). One cyst sample (B7399_C2) had a particularly low number of variants and was excluded from analysis. Unsupervised clustering of cells based on variant profiles was used to characterize cell lineage based on shared accumulation of variants and identify clonal populations (Fig. 1C). This identified 5–7 clusters per animal (Fig. 2). In each animal there was one main cluster that accounted for most (>70%) of the cells and was largely similar to the germline genotype. Comparison of the clusters showed no cell clusters that were unique to any one cyst sample when compared to either cyst or non-cystic samples from the same pig.

**Fig. 2.**
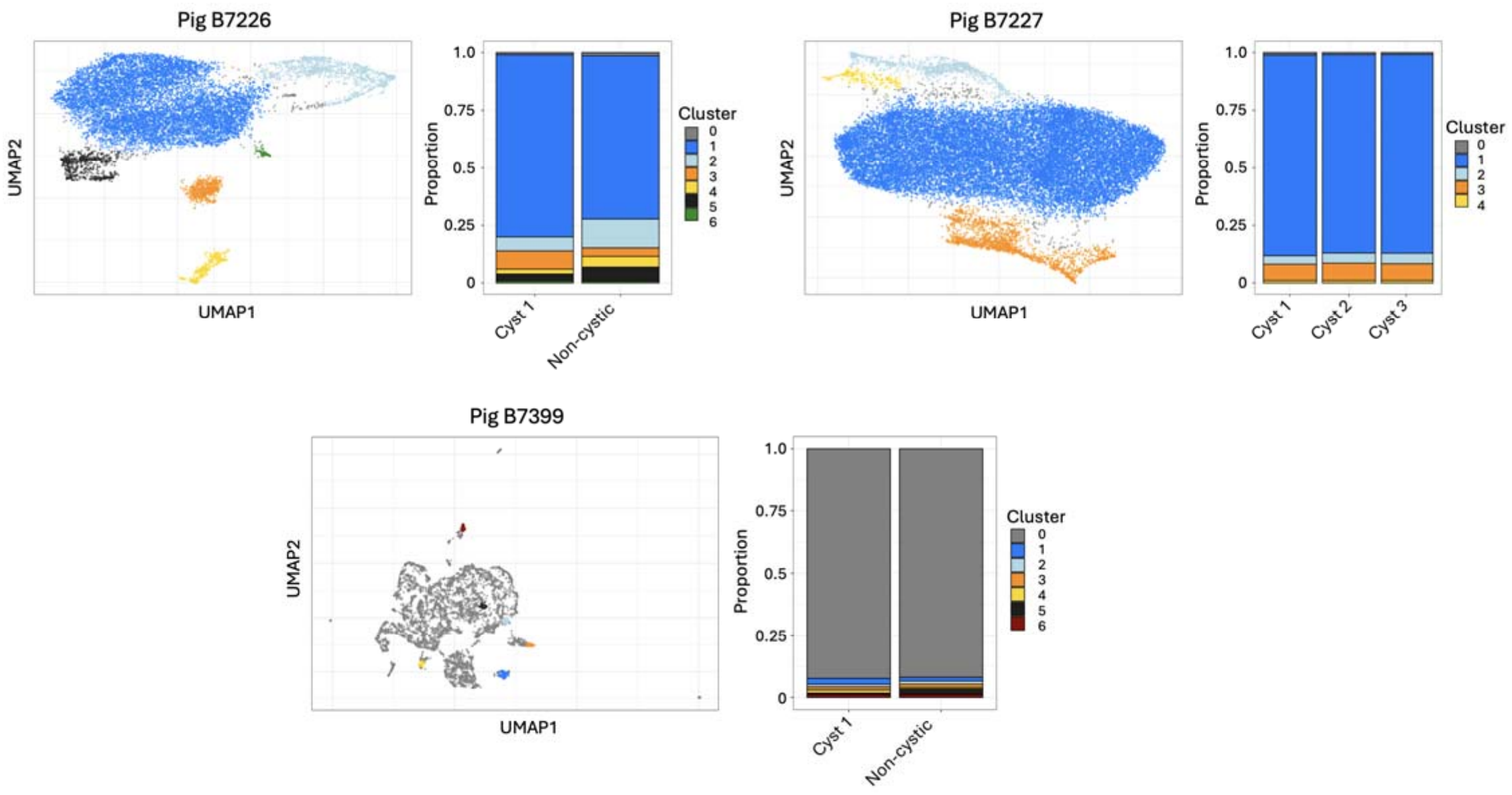
Unsupervised clustering of cells by animal. For each pig, the left panel shows a UMAP plot with each dot representing a single cell, and the right panel plots the proportion of cells in each sample belonging to each cluster.

Eleven potentially pathogenic short variants (single nucleotide variants and indels) were observed in ≥1% of cells, of which 4 were only ever found together in *cis* in one of two complex mutation patterns (Suppl. Table 3, Suppl. Fig. 7). However, none of these mutations drove clustering (Fig. 3, Suppl. Fig. 8, 9), all were represented at similar frequency in cells from both cyst and non-cystic samples (Suppl. Fig. 10), and only one, chr8:g.131016693A>G (*Pkd2* p.Leu705Pro), was observed in more than 10% of cells in any sample.

**Fig. 3.**
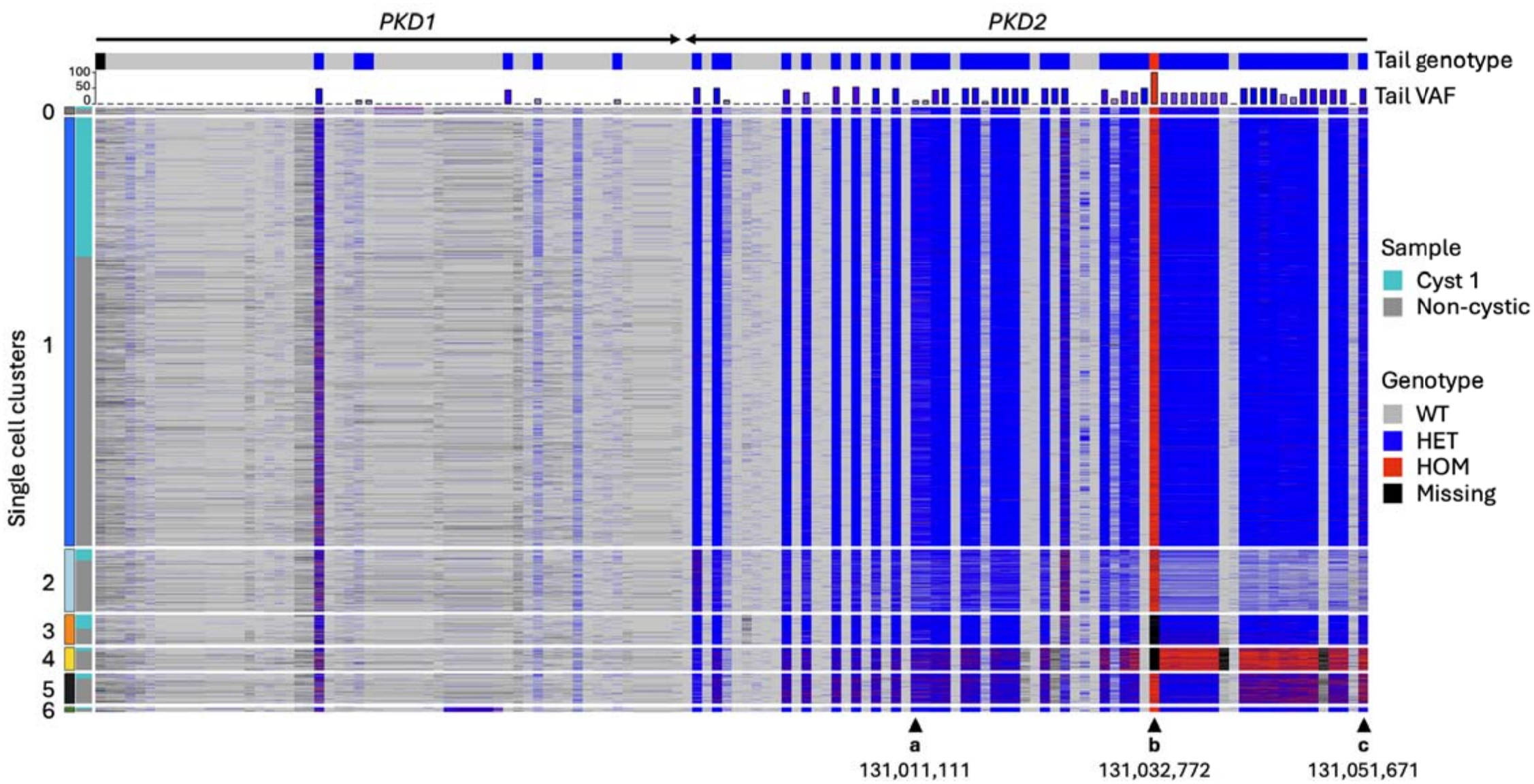
Heatmap for pig B7226. The variants are arranged in columns in order of genomic location from left to right for the *Pkd1* and *Pkd2* genes. Top row represents the genotype called at each position for the tail bulk DNA sample, representing the germline sequence. Immediately below it is a bar plot of the associated variant allele frequencies (VAF) at each position that was used to make the call. Each of the other rows represents single cell sequence from the kidney samples. The arrangement of the rows is indicated on the left, divided into the 7 cell clusters (as depicted in Fig. 2), and then further subdivided by sample into rows for Cyst 1 (cyan) and Non-cystic (grey). Each cell in the heatmap is color coded according to its zygosity: WT, wild-type; HET, heterozygous; HOM, homozygous. Contiguous regions with variants that are blue in the germline but grey or red in the kidney cells indicate potential loss of heterozygosity (LOH). Position markers (a, b, c) are denoted by arrowheads with the chromosome 8 coordinates listed below them. Note mild LOH between markers a and b, and severe LOH between markers b and c, predominantly in clusters 2 and 4 and to a lesser extent in cluster 5.

Examination of the zygosity of cells in the clusters revealed a region of loss of heterozygosity (LOH) spanning 40 kb at the 5’ end of the *Pkd2* gene that was present in several smaller clusters from kidneys of pigs B7226 and B7227 (Fig. 3 and Suppl. Fig. 8) but was not observed in B7399 (Suppl. Fig. 9). Ploidy analysis revealed copy number variation within the same region in the same cell clusters (Fig. 4 and Suppl. Fig. 11) suggestive of partial deletion of chromosome 8 near the 5’ end of the *Pkd2* gene. Importantly, the cell clusters with the deletion were present in cyst and non-cystic samples from both pigs.

**Fig. 4.**
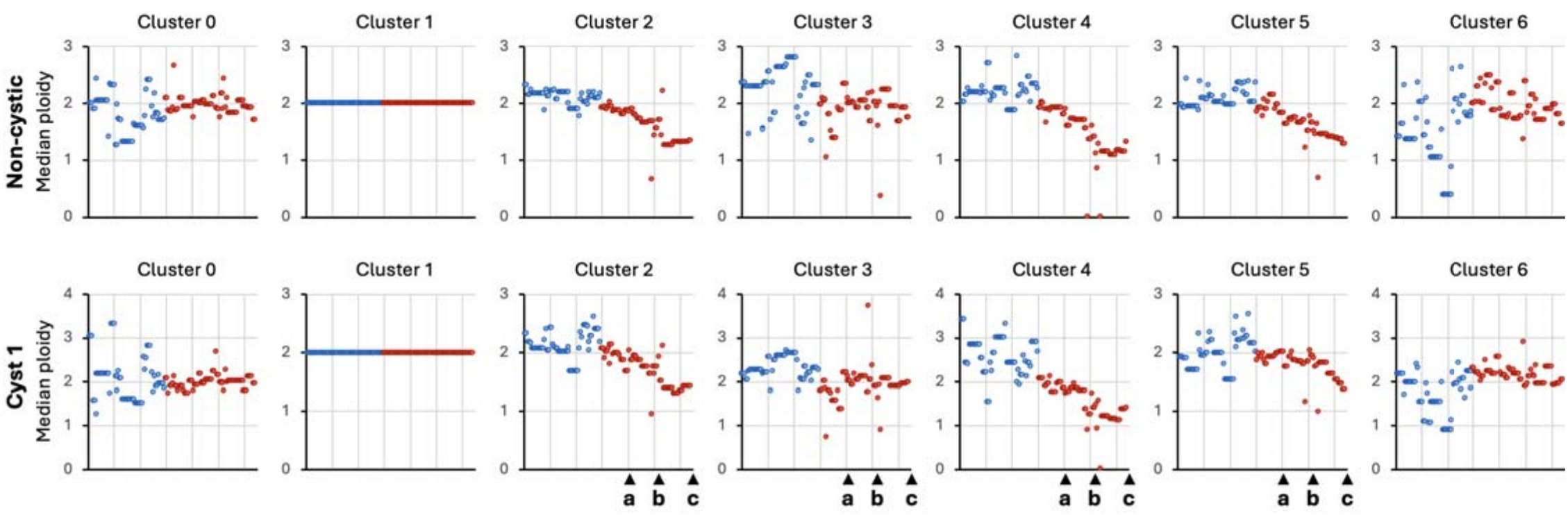
Ploidy analysis of pig B7226 kidney. *Upper row:* Non-cystic sample. *Lower row:* Cyst 1 sample. For each sample, cluster 1 was the reference diploid sample. The horizontal axis represents chromosomal location along the *Pkd1* gene (chromosome 3, blue symbols) and *Pkd2* gene (chromosome 8, red symbols). Ploidy was calculated at the amplicon level but each data point on the plot represents a single variant (with multiple variants per amplicon). A median ploidy of 1 is indicative of deletion of one DNA copy in all cells of a cluster. Position markers (a, b, c) delineate the regions in *Pkd2* with loss of heterozygosity depicted in Fig. 3.

## DISCUSSION

Herein we report the generation of a functionally null pig *Pkd1* allele that causes polycystic kidney disease as an autosomal dominant inherited trait. This is the third pig *Pkd1* model to be reported, with the other two also exhibiting disease in heterozygous animals^22,23^. Our study describes the progression of cysts in pig ADPKD, laying the groundwork for its use as a disease model and for testing of novel therapies, particularly for genetic therapies and for interventions that might require urologic instrumentation. Importantly, because pig *Pkd1* disease models the inheritance of human ADPKD, it is an ideal animal model to test the two-hit hypothesis.

The following criteria support a two-hit mechanism driving cyst formation and growth in an animal that is germline heterozygous for a cystogenic gene: the finding of a deleterious mutation(s), i.e. a likely pathogenic single nucleotide variant (SNV), indel or copy number variation (CNV) in that gene or a functional homolog that is:

A. Located in the allele that does not carry the germline mutation, defining the second hit
B. Observed in somatic tissue but not in the germline, specifying it as a somatic mutation
C. Present in cystic kidney tissue but not in non-cystic tissue, providing evidence that it is associated with cyst formation
D. Observed even in early cysts, providing evidence that it is a driver mutation
E. Found in most or all cells within an individual cyst and exhibits clonality, providing evidence of selective pressure for cells carrying the somatic mutation.

In addition, though not necessarily a hard criterion, we would expect to observe different somatic mutations in different cysts, and between different animals, reflecting the stochastic nature by which somatic mutations arise.

Our experimental design allowed us to evaluate most of these criteria. We studied young pigs at 6–8 months of age, roughly equivalent to adolescence in humans, and small cysts (<2.5 cm diameter) to capture a snapshot of somatic variants in *Pkd1* and *Pkd2* early in cyst development. We were able to compare the somatic variants in cyst-lining cells to that of non-cystic tissue in the same kidneys and across different kidneys and different animals, and also compare them to the germline sequence. Most importantly, by using single cell genomic DNA sequencing, we were able to directly count the frequency of cells within the cysts carrying each somatic variant and the co-occurrence of somatic variants in the same cells, and hence infer clonality. Finally, the absence of *Pkd1* pseudogenes in pigs enhanced the quality and coverage of sequencing and hence the ability to identify variants in the *Pkd1* gene.

Our findings are inconsistent with the two-hit hypothesis. Although we found multiple potentially pathogenic somatic mutations, including SNVs and indels in *Pkd1* and *Pkd2*, and one region of CNV in *Pkd2*, most of them constituted less than 10% of cells in a cyst, none of the short variants was clonal, and all variants were similarly represented in cysts and non-cystic cells. Instead, our findings are indicative of a surprisingly high degree of somatic mosaicism in the kidney, with multiple hotspots within the *Pkd* genes.

A concern in interpreting somatic short variants detected at very low frequency is distinguishing true variants from sequencing error. We were able to discount this because we used a conservative filtering threshold (≥1% of cells called as heterozygous), achieved high read depth per cell, and observed for each sample a plausible distribution of VAF per cell around 50%. Apparent observations of CNV also have to be interpreted cautiously because, with our method, allelic dropout in an amplicon could be a potential confounder. However, this is exceedingly unlikely to explain our results because the region of CNV observed in *Pkd2* spanned 22 amplicons.

Previous studies that examined the two-hit hypothesis all used human ADPKD kidneys at advanced stages of disease, obtained either at nephrectomy for ESKD and/or massive size ^3,4,24–28^, or at autopsy^29,30^, and from which it is likely that moderately to extremely large cysts were selected.^5^ Early studies used end-point PCR to amplify and qualitatively detect LOH or somatic variants^3,24,27–30^, sometimes even preceded by a pre-amplification step (e.g., 50 cycles of PCR with random primers)^25,26^ or by an initial expansion of the cells by culture^4^. With such methods, even small biases in allele abundance and amplification efficiency could have been greatly magnified, yielding misleading results. More modern studies have used next generation sequencing but these still require a library amplification step.^5,6^ These studies suggested that 9% to 18% of cysts exhibited LOH in the *PKD1* or *PKD2* gene, and as many as 90% of cysts carried short somatic mutations with VAF of up to 50%, suggestive of clonality. By contrast, in the one study that used state-of-the-art techniques for bulk sequencing, namely unique molecular identifiers (UMI), duplex sequencing and high sequencing depth (>500–1000x coverage) to more accurately estimate VAF, the range of VAF in cysts was shown to be much lower (0.3–4.0%).^31^ All prior studies used bulk DNA sequencing which averages out the mutational pattern of all cells in aggregate and does not allow assessment of the variability of mutational patterns between cells which is requisite to reconstruct cell lineages. Finally, no study to date has evaluated the frequency of somatic mutations in non-cystic kidney tissue. In the light of our current findings, we now postulate that those previous findings may have been manifestations of somatic mosaicism, with their frequency magnified both by the advanced age and disease stage of the kidneys and by amplification steps prior to sequencing.

A growing literature in recent years has shown that mutations occur at a high rate in normal somatic cells and accumulate linearly with age.^32^ Thus, each cell in the body can have a slightly different genomic sequence, a phenomenon that has been termed somatic mosaicism. There is also considerable variability in somatic mutation rates between tissues and cell types.^9^ Surprisingly, renal proximal tubules have been found to have some of the highest somatic mutation rates among normal human tissues.^10,33,34^ Certain genomic locations, termed hotspots, are particularly prone to mutation.^35^ Many of the DNA structural elements that predispose to somatic mutation, including GC-rich regions, polypyrimidine tracts, and G-quadruplexes, are found in the *PKD1* gene^36,37^. Even mutations that were conventionally thought to drive oncogenic transformation are often found in normal tissues. For example, *NOTCH1* mutations have been observed with high frequency in the normal human esophagus and increase dramatically with age, with the majority of cells carrying a mutation after age 40.^38,39^ In short, it is perhaps not unexpected that renal epithelial cells in ADPKD cysts might exhibit somatic mosaicism, particularly in aging kidneys and in the *PKD1* gene. In the absence of normal control tissue for comparison, this could be misconstrued as representing driver mutations or second hits.

Our study had a number of limitations. Because of the amplicon-based method of sequencing, we achieved only 70% coverage overall, with notable omission of exon 1 of the *Pkd1* gene, but this is similar to most other studies.^5,31^ We were also unable to determine the phase of any somatic variants, but this would only have been important if we had identified a potential driver mutation. Our amplicons were also not designed to identify any deep intronic variants that could have affected splicing. Finally, we were limited by the number of animals and cysts that we could feasibly study.

In conclusion, in a pig heterozygous *Pkd1* model, we found development of multiple kidney cysts in the absence of a detectable second hit, but we also noted the widespread presence of low frequency somatic mosaicism with both short somatic variants and large structural deletion in *Pkd1* and *Pkd2* genes even in non-cystic kidney tissue. Future studies with larger sample sizes are now needed to validate these findings.

## MATERIALS AND METHODS

### Sex as a biological variable

Pigs of both sexes were included in the study. Because of the small number of animals, no differences between the sexes could be determined.

### Generation of *PKD1* pigs

A *Pkd1* allele containing the ortholog of the human R3277C mutation (R3278C in exon 29 in the pig) and a blasticidin resistance cassette in intron 30 (Suppl. Fig. 1) was engineered into the *Pkd1* gene in Yucatan miniature swine by recombinant adeno-associated virus gene targeting in fetal fibroblasts, followed by somatic cell nuclear transfer using methods described previously^18^. Heterozygous pigs were observed to have polycystic kidneys starting *in utero*, consistent with a null or severe loss-of-function allele. Three heterozygous *Pkd1*^+/R3278C^ ^Blast^ pigs were generated for this study by breeding cloned heterozygous male *Pkd1*^+/R3278C^ ^Blast^ pigs to wild-type *Pkd1*^+/+^ females. Two males (B7226, B7227) were littermates. The third (B7399) was from a different litter. The two sires of all three animals were cloned animals from the same cell line, so all animals had genetically identical sires. Pigs were generated, housed and organs harvested at Exemplar Genetics, Coralville, IA.

### Ultrasound scanning

Pigs underwent *in vivo* ultrasound scanning monthly from 3 months of age. Animals were sedated for the procedure with a mixture of xylazine and Telazol (tiletamine and zolazepam) given intramuscularly, with isoflurane added by inhalation if needed. The ultrasound probe was positioned inferior to the ribs and anterior to the vertebral transverse process, in the paralumbar fossa. Each pig was euthanized when at least one kidney cyst was ≥2 cm in diameter. At the time of organ harvest, ultrasound was also performed on the *ex vivo* kidney using an L12–3 MHz linear probe to accurately localize the cysts.

### Cyst and non-cystic kidney cell sample preparation

Kidneys were excised and shipped overnight on ice to the University of Kansas Medical Center. The visual appearance of the exterior of the kidney and the *ex vivo* ultrasound images were used as guides to the location of the largest cyst(s). Each kidney cyst was manually bisected and the two hemicysts laid open so that their interiors could be filled with a prewarmed solution of 0.5 mg/mL trypsin and 0.2 mg/mL EDTA in Hank’s balanced salt solution (Sigma T3924) and incubated at 37°C for 30 minutes. The dissociated cells were collected with a pipette. The cyst wall was gently scraped with a blunt spatula to ensure most of the lining epithelial cells were captured. The cell suspension was then passed sequentially through 100 µm and 70 µm filters to remove large cell debris and clumps and sedimented by centrifugation. Contaminating erythrocytes were lysed with Red Blood Cell Lysis Solution (Miltenyi Biotec). Non-cystic samples were obtained by excising a small block of visibly non-cystic kidney tissue, which was then dissociated into single cells using a gentleMACS Octo dissociator (Miltenyi) and processed in the same way as the cyst cells.

### Single cell DNA library preparation and sequencing

Cell suspensions were resuspended in Tapestri cell buffer (Mission Bio, South San Francisco, CA) and counted. Up to 120,000 cells in a 35 µl volume were loaded into the Tapestri instrument (Mission Bio) for single cell droplet encapsulation, proteolytic lysis with genomic DNA release, and cellular barcoding, performed according to the manufacturer’s instructions. To generate the amplicon library for sequencing, we used Tapestri Designer software to design 124 custom primer pairs to generate amplicons of 420–435 bp covering the exons of the pig *Pkd1* and *Pkd*2 genes, together with 100 bp of intronic sequence adjacent to each exon-intron boundary to capture splicing mutations (Suppl. Fig. 2 and Suppl. Data File 1). Regions with >70% GC content are difficult to amplify and were omitted, so the achieved coverage of the target region was 70%. PCR libraries were sequenced on an Illumina NovaSeq X Plus with target read depth of 80x.

### Tail DNA preparation and sequencing

To determine the germline genomic DNA sequence, tail biopsies from each of the three pigs were collected for bulk genomic DNA isolation, used to generate amplicon libraries using Tapestri Bulk NGS Ancillary Kit, and sequenced.

### Bioinformatic and statistical analysis

FASTQ files generated from the sequenced libraries were processed using the MissionBio Tapestri Pipeline (version 3.6). The pipeline demultiplexed reads, aligned them to the reference pig genome (Feb 2017, Susscrofa build 11.1) and assigned cell barcodes using correlation UMAP or completeness cell calling algorithm, as dictated by the pipeline. Cells were genotyped within the pipeline with the Haplotyper algorithm in gVCF mode from Sentieon’s DRIVER, with calls jointly genotyped across all cells with GVCFTyper.

After preprocessing, cells were imported into the optima R package (version 1.1.0){Pei, 2023 #5041}. Variant allele frequency (VAF) was used to filter low-quality genotype calls from the Tapestri pipeline, with wild-type, heterozygous, and homozygous calls retained if their VAF was ≤5%, ≥30% and ≥95%, respectively. Calls outside this range were reclassified as missing. Cells with genotype quality less than 30 or read depth less than 10 were removed as low quality. Variants genotyped in fewer than 50% of cells and cells with fewer than 50% of variants genotyped were removed. Variants with fewer than 1% of cells mutated across all samples within the same pig were removed.

To identify cell populations, the VAF matrix of all variants passing quality thresholds was reduced to two dimensions using UMAP (umap package, version 0.2.10.0). Cells were clustered on the UMAP embedding with DBSCAN (dbscan package, version 1.2.4). Individual short variants were annotated by first mapping to any reference pig SNPs in the Ensembl database. The majority of variants did not directly map to a reference SNP and were annotated manually. Variants were classified as likely pathogenic if they fulfilled one of the following criteria: (a) truncating mutation; (b) missense mutation orthologous to a pathogenic or likely pathogenic human variant based on the ADPKD Variant Database (pkdb.mayo.edu) or ClinVar, or an AlphaMissense score >0.564^20^; (c) mutation of canonical splice donor or acceptor site. Complex mutations were defined as two or more short variants that occurred together in the same cells but were not observed separately in ≥1% of cells.^21^

Ploidy analysis was performed using the optima package. The majority cell cluster for each pig kidney was designated as the diploid reference. After normalizing raw read counts per amplicon to correct for variation in sequencing depth, the ploidy of each amplicon in each cell was estimated by scaling each cell’s normalized counts against the mean normalized count of the corresponding amplicon in the diploid reference.

Plots were generated in R (version 4.5) using ggplot2 (version 4.0.3) and ComplexHeatmap (version 2.26.1).

### Study Approval

All animal experiments were approved by the Precigen Exemplar Institutional Animal Care and Use Committee and by the Animal Care and Use Review Office at the US Army Medical Research and Development Command.

### Data Availability

All data values for the graphs are in the Supporting Data Values XLS file. Single cell genomic sequence raw data are deposited in the Raw single cell DNA sequencing data will be deposited in the NCBI Gene Expression Omnibus and be made publicly available (accession number pending). Custom code used for bioinformatic analysis is available from the corresponding author upon reasonable request.

## Supporting information

Supporting Data Values

## AUTHOR CONTRIBUTIONS

A.Y., D.W., C.W. and C.R. designed the study. D.W., S.P., C.W. and B.B. carried out the experimental work. R.G.S. and D.P. performed the bioinformatic data analysis. A.Y. secured funding, supervised the project and wrote the manuscript with input from all co-authors.

## AI DISCLOSURE

The authors declare that no AI tools were used in the original research for or writing of this article.

## ACKNOWLEDGEMENTS

We thank Parker Wilson at the University of Pennsylvania for helpful advice and Rachel Agoglia and Britney Otero at Mission Bio for assistance with interpretation of bioinformatic outputs.

