## Supplemental Material for "Somatic variants in a pig model of early autosomal dominant polycystic kidney disease"

### SUPPLEMENTARY MATERIALS

#### Supplementary Tables

Supplementary Table 1. Models of cyst number and volume growth in *Pkd1* pigs
Supplementary Table 2. Quality control metrics from Tapestri Pipeline report
Supplementary Table 3. Assessment of variant pathogenicity

#### Supplementary Figures

Suppl. Fig. 1. Design of amplicons for generation of genomic DNA sequencing libraries

Suppl. Fig. 2. *In vivo* ultrasound of *Pkd1* pig kidney

Suppl. Fig. 3. Kidney cyst progression in *PkdD1* pigs

Suppl. Fig. 4. Example of abutting cysts, showing their evolution over time

Suppl. Fig. 5. Example of septated/fused cyst

Suppl. Fig. 6. Complex somatic mutation patterns in pig kidneys

Suppl. Fig. 7. Heatmap for pig B7227

Suppl. Fig. 8. Heatmap for pig B7399

Suppl. Fig. 9. Bar plots of pathogenic or likely pathogenic variants

Suppl. Fig. 10. Ploidy analysis of three pig B7227 kidney cyst samples

**Supplementary Table 1.** Models of cyst number and cyst volume growth in *Pkd1* pigs

| | $\beta$ | $\exp(\beta)$ | *P* value |
|---|---|---|---|
| log(TCN) | 0.27993 | 1.323 | <0.0001 |
| log(TCV) | 0.4189 | 1.520 | <0.0001 |

Total cyst volume (TCV) was determined by summing the volume of all the cysts in each kidney. The volume of each individual cyst was estimated from its diameter, d, assuming spherical volume, as $\pi d^3/6$.

Linear mixed models for repeated measures were fitted. The dependent variable was natural log-transformed total cyst number per kidney (TCN) or TCV per kidney; age was the fixed effect and a random intercept was included. $\beta$ shows the coefficient for age. $\exp(\beta)$ can be interpreted as the proportionate change in TCN or TCV for a 1 month increment in age.

**Supplementary Table 2.** Quality control metrics from Tapestri Pipeline report

| Sample Name | Cells called | Panel uniformity[1] | Mean reads/cell/amplicon[2] | Reads mapped to target[3] |
| --- | --- | --- | --- | --- |
| B7226_C1 | 3558 | 88.7% | 242 | 93.2% |
| B7226_N | 9040 | 81.4% | 153 | 84.9% |
| B7227_C1 | 2631 | 88.7% | 325 | 92.4% |
| B7227_C2 | 17467 | 87.1% | 88 | 94.7% |
| B7227_C3 | 8285 | 82.3% | 165 | 92.7% |
| B7399_C1 | 3258 | 87.9% | 220 | 95.7% |
| B7399_C2 | 24946 | 83.9% | 87 | 97.4% |
| B7399_N | 1653 | 79.8% | 608 | 92.9% |

[1]Number of amplicons that have mean reads to the amplicon above 0.2 * the mean reads per amplicon per cell. Acceptable range ≥60%.

[2]Floor of the mean reads per cell divided by the number of amplicons in the panel. Acceptable range ≥20.

[3]Percent of reads mapped to the reference genome. Acceptable range ≥70%.

**Supplementary Table 3.** Pathogenic or likely pathogenic short somatic variants

| Gene | Location[a] | Gene location | Variant | Predicted protein domain | Amino-acid mutation | Mutation type | Pathogenicity |
|---|---|---|---|---|---|---|---|
| *Pkd1* | 39869575 | Exon 10, CDS | GC/G | LDL receptor class A | p.Ala707Leufs*3 | indel, frameshift, truncating | Pathogenic human variant 2085delC, Ala696fs89X in Mayo database |
| *Pkd1* | 39873897 | Exon 15, CDS | T/TC | N-terminal extracellular domain, PKD repeat | p.Gln1319Profs*58 | indel, frameshift, truncating | LP |
| *Pkd1* | 39873897 | Exon 15, CDS | TC/T | N-terminal extracellular domain, PKD repeat | p.Gln1319Serfs*36 | indel, frameshift, truncating | LP |
| *Pkd1* | 39875529 | Exon 15, CDS | G/GT | N-terminal extracellular domain, PKD repeat | p.Gln1861Profs*205 | indel, frameshift, truncating | LP |
| *Pkd1* | 39876315[b] | Exon 15, CDS | CCCACTCCT/C | N-terminal extracellular domain, PKD repeat | p.His2123Profs*139 | indel, frameshift, truncating | LP |
| *Pkd1* | 39876325 [b] | Exon 15, CDS | C/G | N-terminal extracellular domain, PKD repeat | p.Tyr2125* | nonsense | LP |
| *Pkd1* | 39876327 [b] | Exon 15, CDS | T/TAGGAGTGG | N-terminal extracellular domain, PKD repeat | p.Gln2127Glyfs*11 | indel, frameshift, truncating | LP |
| *Pkd1* | 39876335 [b] | Exon 15, CDS | G/A | N-terminal extracellular domain, PKD repeat | p.Gly2129Arg | missense | LP, Alpha missense |
| *Pkd2* | 131,013,124 | Exon 11, CDS | GT/G | C-terminal cytoplasmic tail | p.Asn722Thrfs*15 | indel, frameshift, truncating | Pathogenic human variant 2159delA, Asn720fs16X in Mayo database |
| *Pkd2* | 131,016,693 | Exon 10, CDS | A/G | C-terminal cytoplasmic tail | p.Leu705Pro | missense | LP, Alpha missense |
| *Pkd2* | 131,051,515 | Intron 1 | C/T | | | splice acceptor site mutation | LP |

All pathogenic or likely pathogenic variants identified in an exon or flanking canonical splice site of *Pkd1* and *Pkd2* are shown.
CDS, coding sequence; LP, likely pathogenic

[a]Chromosomal location (Susscrofa build 11.1) on chromosome 3 (*Pkd1*) or 8 (*Pkd2*)

[b]These four short variants were present in one of two complex mutation patterns (see Suppl. Fig. 6).

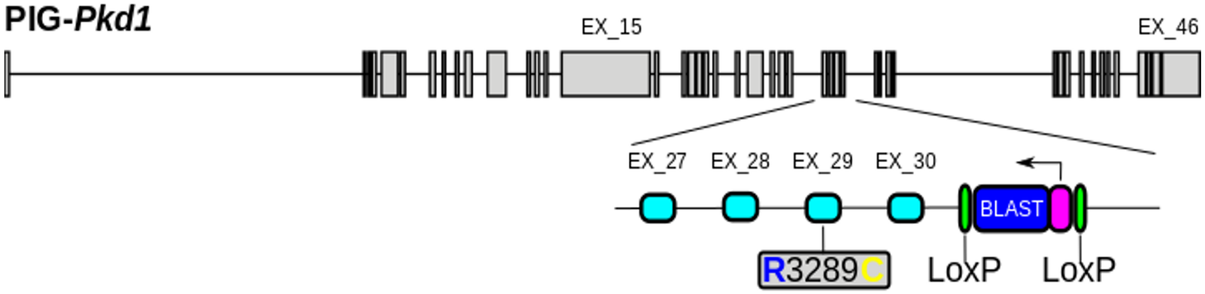


**Suppl. Fig. 1.** Design of pig *Pkd1* allele. Gene targeting was used to introduce a R3289C mutation, along with a blasticidin resistance gene cassette (BLAST) flanked by LoxP sites in intron 30.

A

B

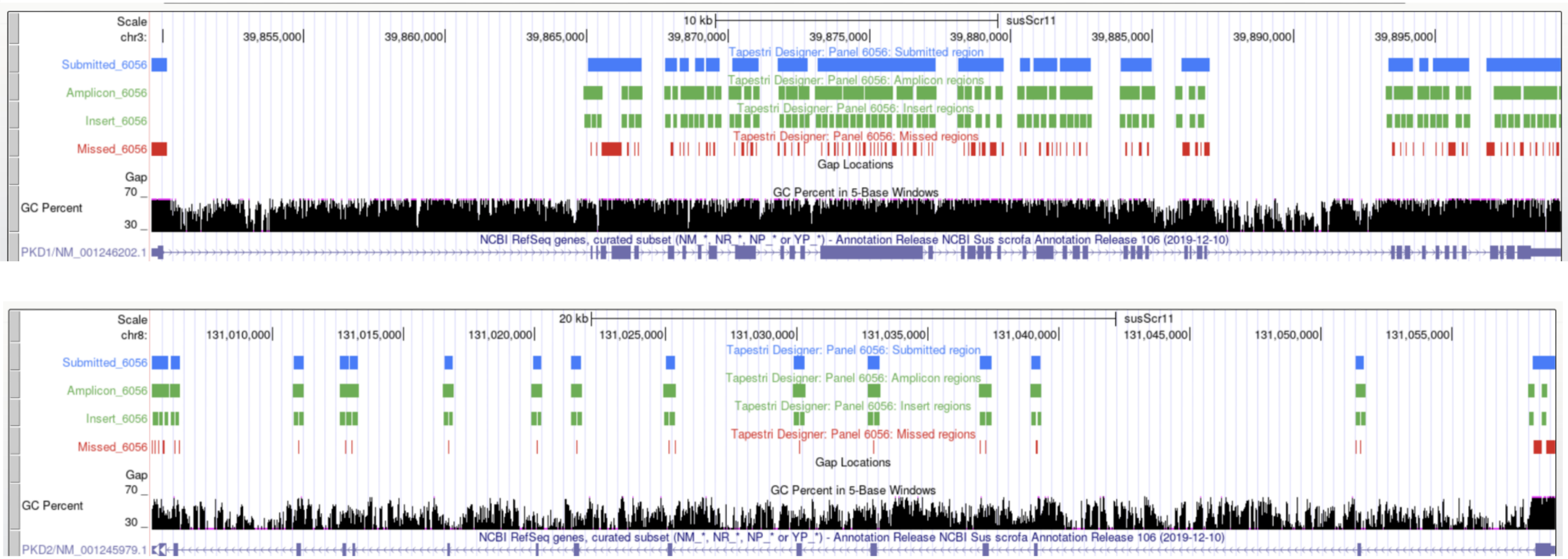


**Suppl. Fig. 2.** Design of amplicons for generation of genomic DNA sequencing libraries. Images show screenshots of the UCSC genome browser for Sus scrofa *Pkd1* (**A**) and *Pkd2* (**B**) genes (build 11.1). Starting from the top, the visible tracks are as follows. **Black:** Scale bar and chromosome coordinates. **Blue:** Gene regions submitted to Tapestri Designer for amplicon design (all exons and 100 bp flanking intron regions). **Green:** Designed amplicons (including primer regions) and predicted inserts (excluding primer regions). **Red:** Submitted regions that were missed (not covered by amplicons). **Black:** Percent GC content in 5 base windows in histogram format, limited to 30–70% range. **Lavender:** RefSeq gene organization. Thick blocks represent coding regions of exons, thin blocks are untranslated regions, and the thin line connecting the exons represents the intronic regions. Arrows indicate the direction of transcription.

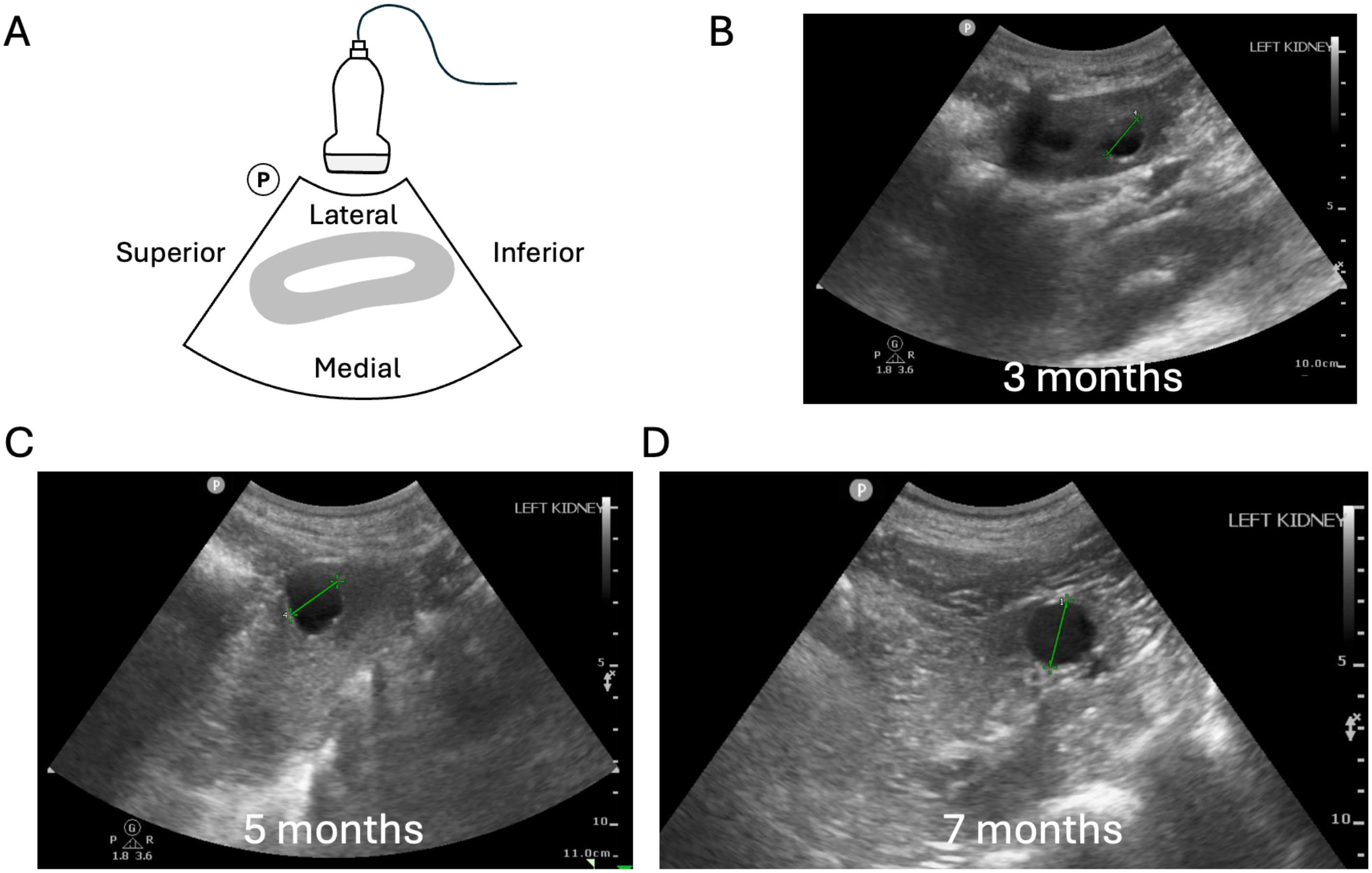


**Suppl. Fig. 3.** *In vivo* ultrasound of *Pkd1* pig kidney. **A.** Orientation for long axis view. The ultrasound probe is placed immediately inferior to the ribs and anterior to the transverse processes of the vertebrae, in an area referred to as the “paralumbar fossa”. **B–D.** Serial scans of the same pig and kidney at different ages, showing progressive growth of a cyst. Green ruler indicates the diameter of the cyst.

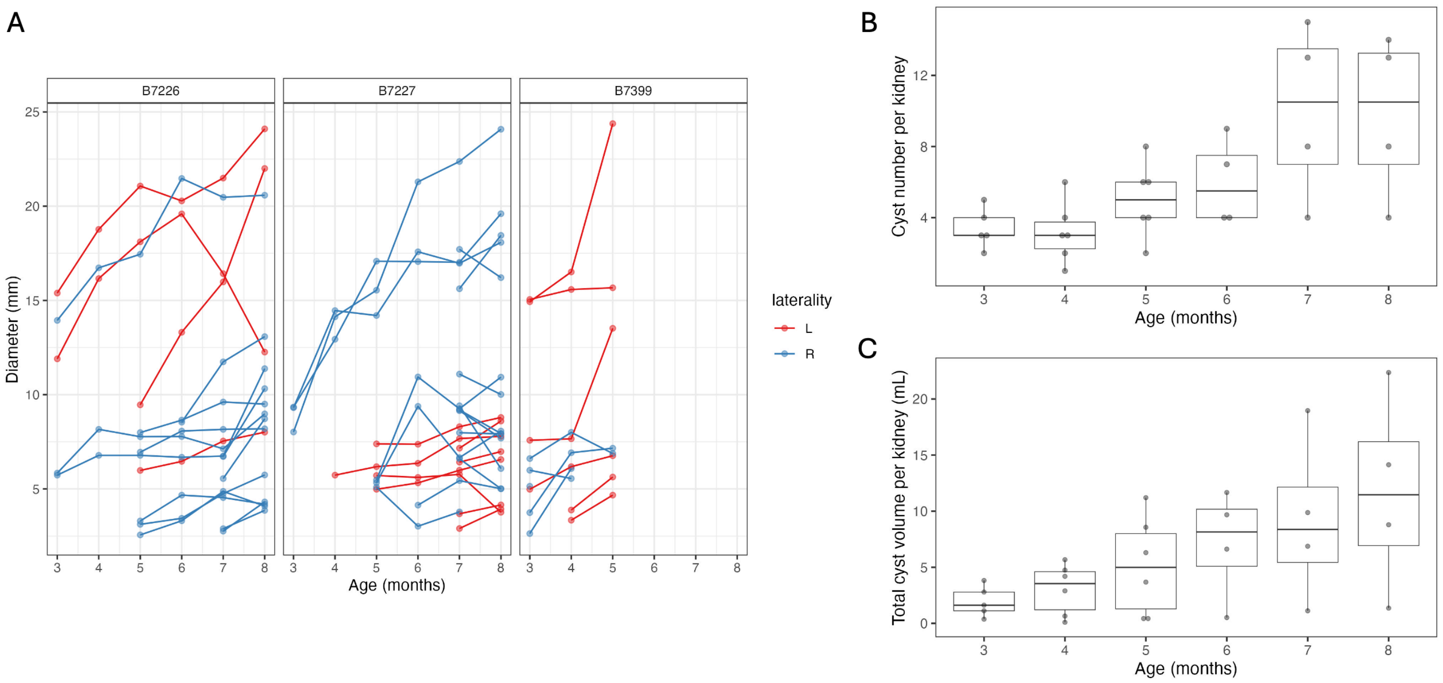


**Suppl. Fig. 4.** Kidney cyst progression in *Pkd1* pigs. **A.** Trajectories of each individual cyst, tracked from 3 months of age or time of first appearance until time of euthanasia, showing change in cyst diameter. Each panel shows one pig, with its two kidneys color-coded. **B.** Total cyst number for each kidney at different ages. Box plots show the median, first and third quartiles. **C.** Total cyst volume for each kidney at different ages. The volume of each individual cyst was calculated from its diameter, d, assuming spherical volume, as $\pi d^3/6$ and summed for all the cysts in each kidney.

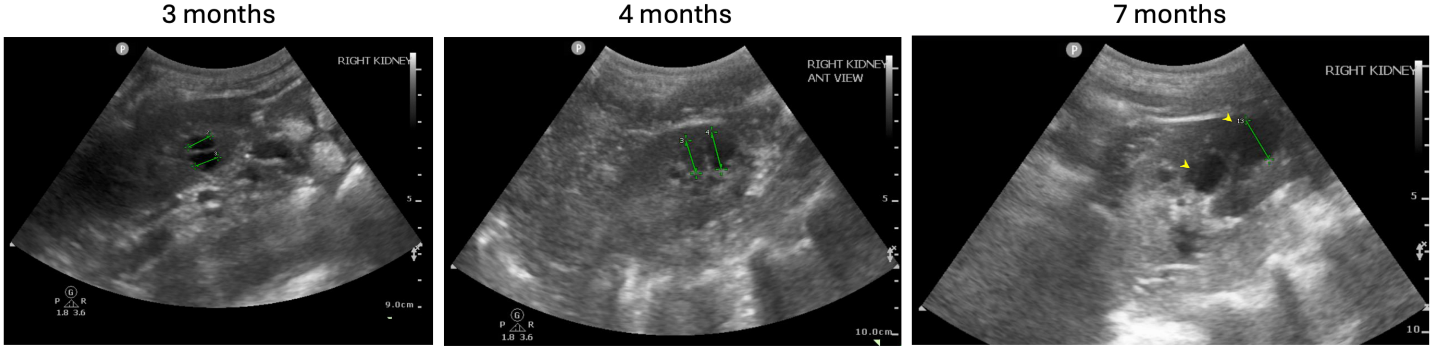


**Suppl. Fig. 5.** Example of abutting cysts, showing their evolution over time. Ultrasound scan at 3 months shows either one cystic cavity with two compartments, or two small cysts abutting each other, separated by a very thin wall or septation. By 7 months, these have grown apart and are clearly two discrete cysts (arrowheads).

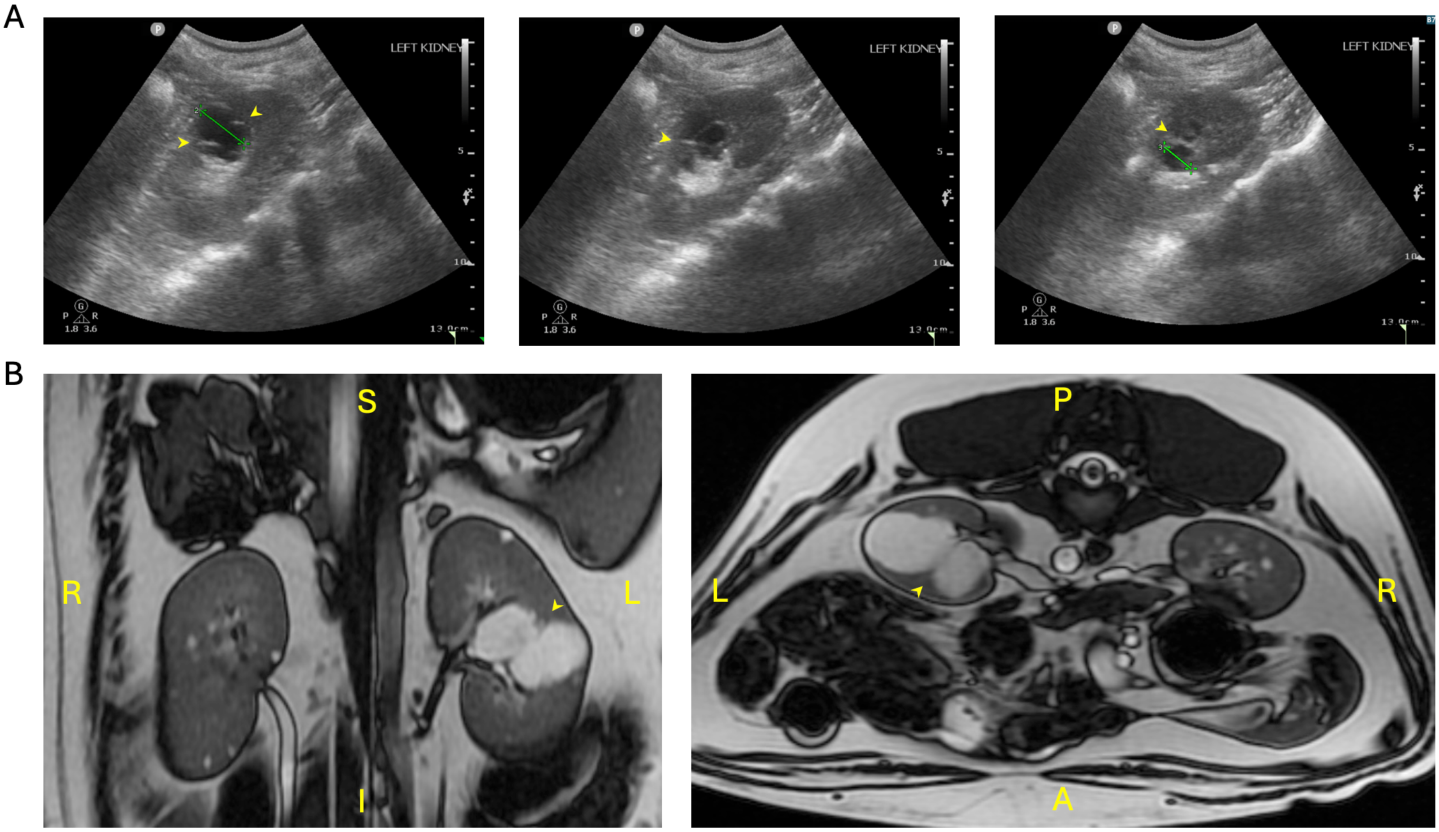


**Suppl. Fig. 6.** Example of septated/fused cyst. **A.** Ultrasound scan showing serial images from anterior (left) to posterior (right) of the left kidney. Orientation of scan is same as in Suppl. Fig. 2. Thin walls or septations apparently separating two cysts are indicated by yellow arrowheads. **B.** MRI scan using FIESTA sequence in coronal (left) and axial (right) view. Note appearance of the same pair of adjacent cysts on the left kidney, separated by a poorly resolved wall (arrowheads). L, left; R, right; S, superior; I, inferior; A, anterior; P, posterior

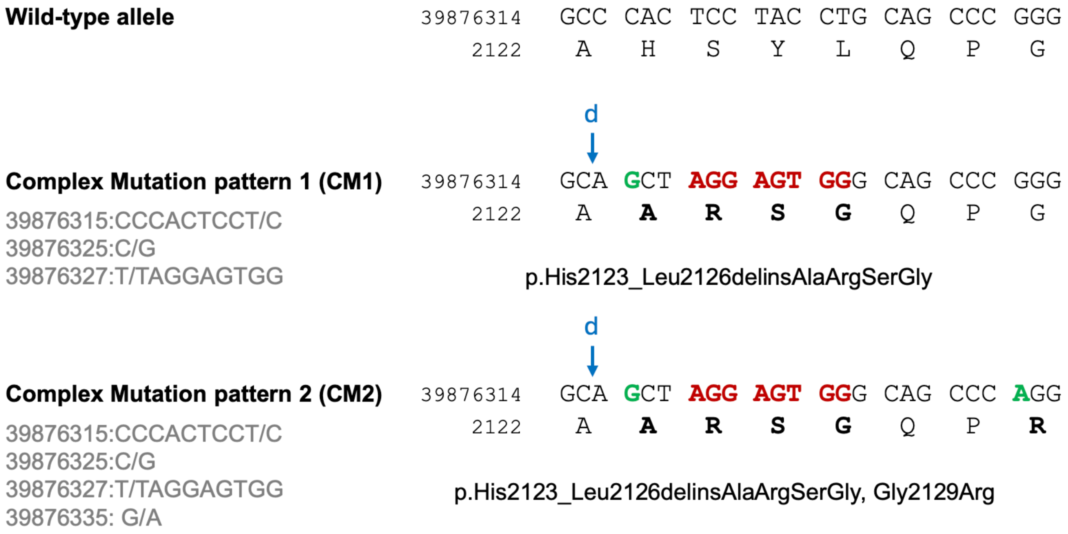


**Suppl. Fig. 7.** Complex somatic mutation patterns in pig kidneys. Four short variants on chromosome 3 spanning 21 nucleotides within the *Pkd1* gene were present only in combination in one of two patterns (CM1 and CM2). *Left:* List of short variants in each complex mutation pattern. *Right:* Nucleotide and predicted protein sequence of the mutant allele. d, deletion of 8 nucleotides; red letters, insertion of 8 nucleotides; green letters, single nucleotide substitutions.

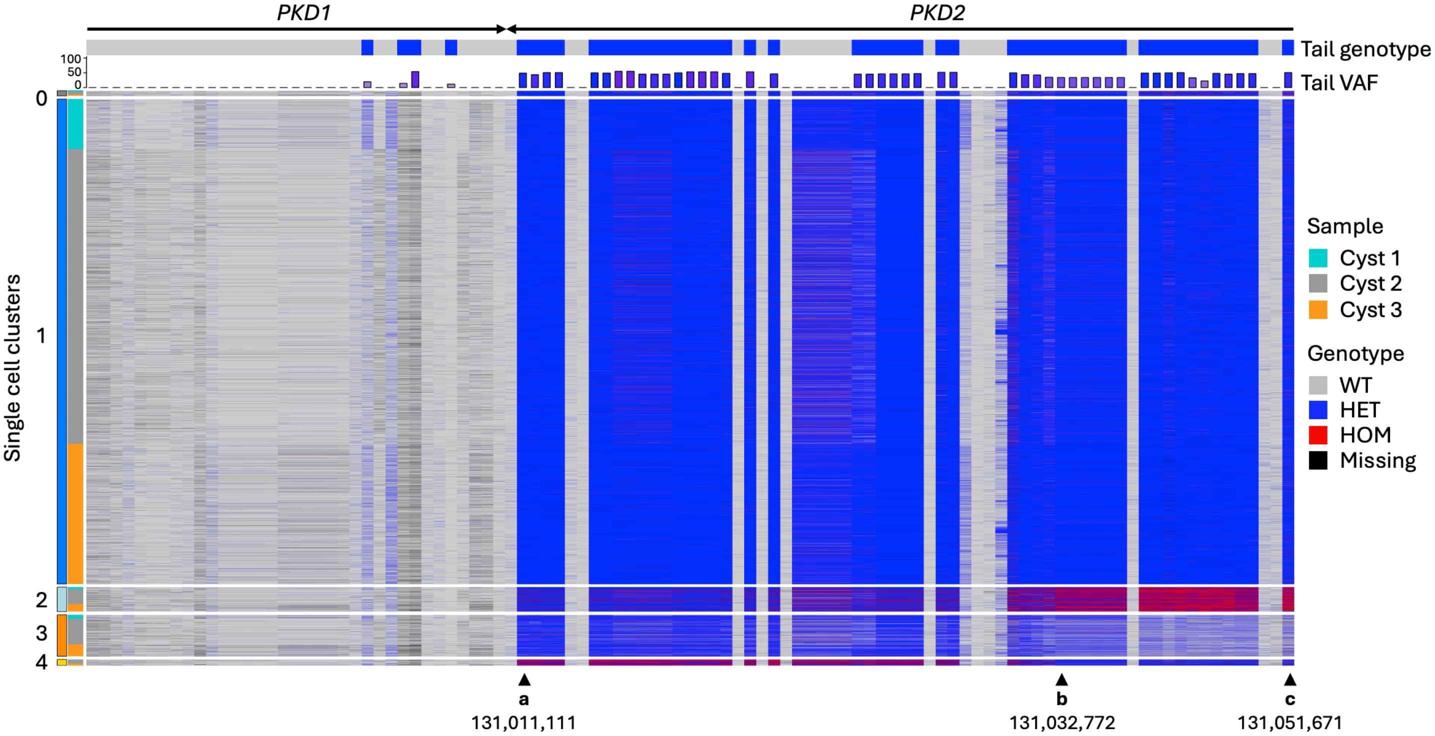


**Suppl. Fig. 8.** Heatmap for pig B7227. The variants are arranged in columns in order of genomic location from left to right for the *Pkd1* and *Pkd2* genes. Top row represents the genotype called at each position for the tail bulk DNA sample, representing the germline sequence. Immediately below it is a bar plot of the associated variant allele frequencies (VAF) at each position that was used to make the call. Each of the other rows represents single cell sequence from the kidney samples. The arrangement of the rows is indicated on the left, divided into the 5 cell clusters (as depicted in Fig. 2), and then further subdivided by sample into rows for Cyst 1 (cyan), Cyst 2 (grey) and Cyst 3 (orange). Each cell in the heatmap is color-coded according to its zygosity: WT, wild-type; HET, heterozygous; HOM, homozygous. Contiguous regions with variants that are blue in the germline but grey or red in the kidney cells indicate potential loss of heterozygosity (LOH). Position markers (a, b, c) are denoted by arrowheads with the chromosome 8 coordinates listed below them. Note LOH predominantly between markers a and b in cluster 4, and between markers b and c in clusters 2 and 3.

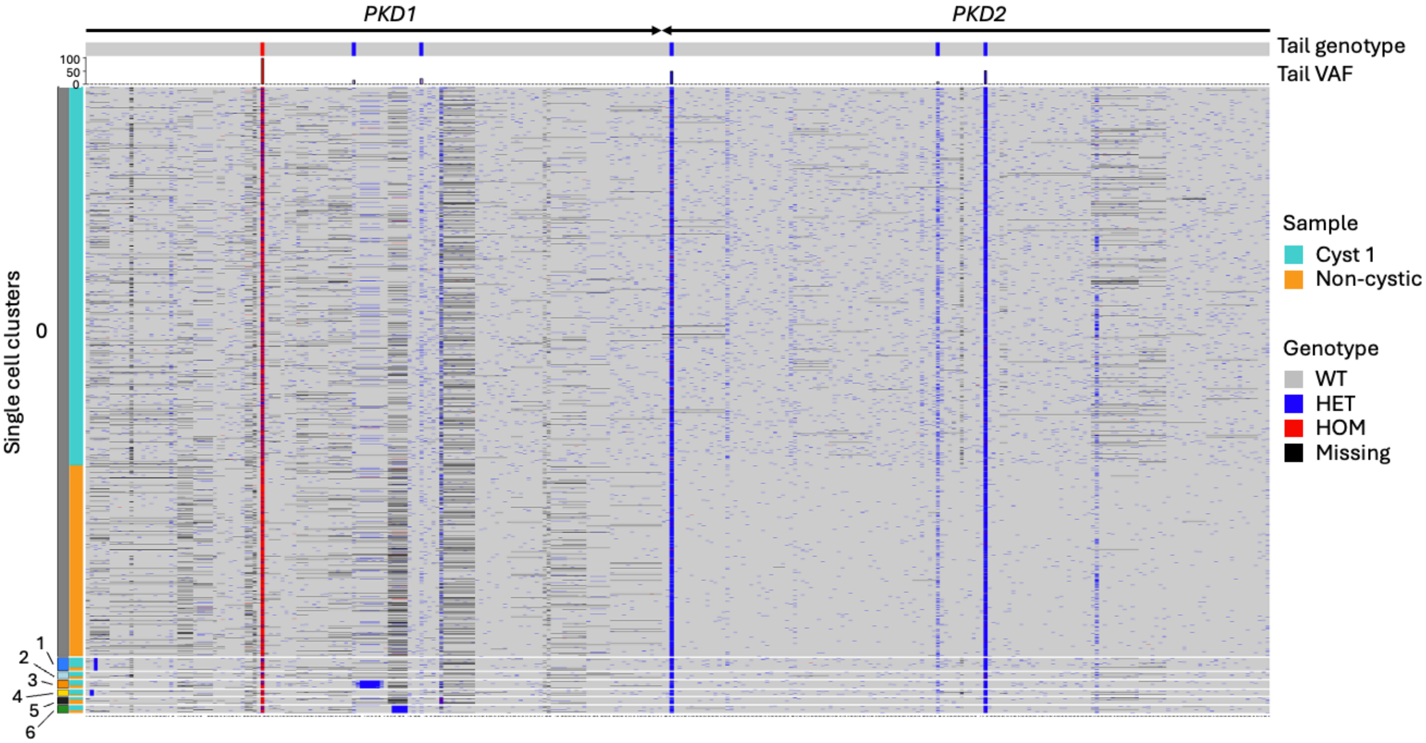


**Suppl. Fig. 9.** Heatmap for pig B7399. The variants are arranged in columns in order of genomic location from left to right for the *Pkd1* and *Pkd2* genes. Top row represents the genotype called at each position for the tail bulk DNA sample, representing the germline sequence. Immediately below it is a bar plot of the associated variant allele frequencies (VAF) at each position that was used to make the call. Each of the other rows represents single cell sequence from the kidney samples. The arrangement of the rows is indicated on the left, divided into the 7 cell clusters (as depicted in Fig. 2), and then further subdivided by sample into rows for Cyst 1 (cyan) and Non-cystic (orange). Each cell in the heatmap is color-coded according to its zygosity: WT, wild-type; HET, heterozygous; HOM, homozygous. No loss of heterozygosity is observed.

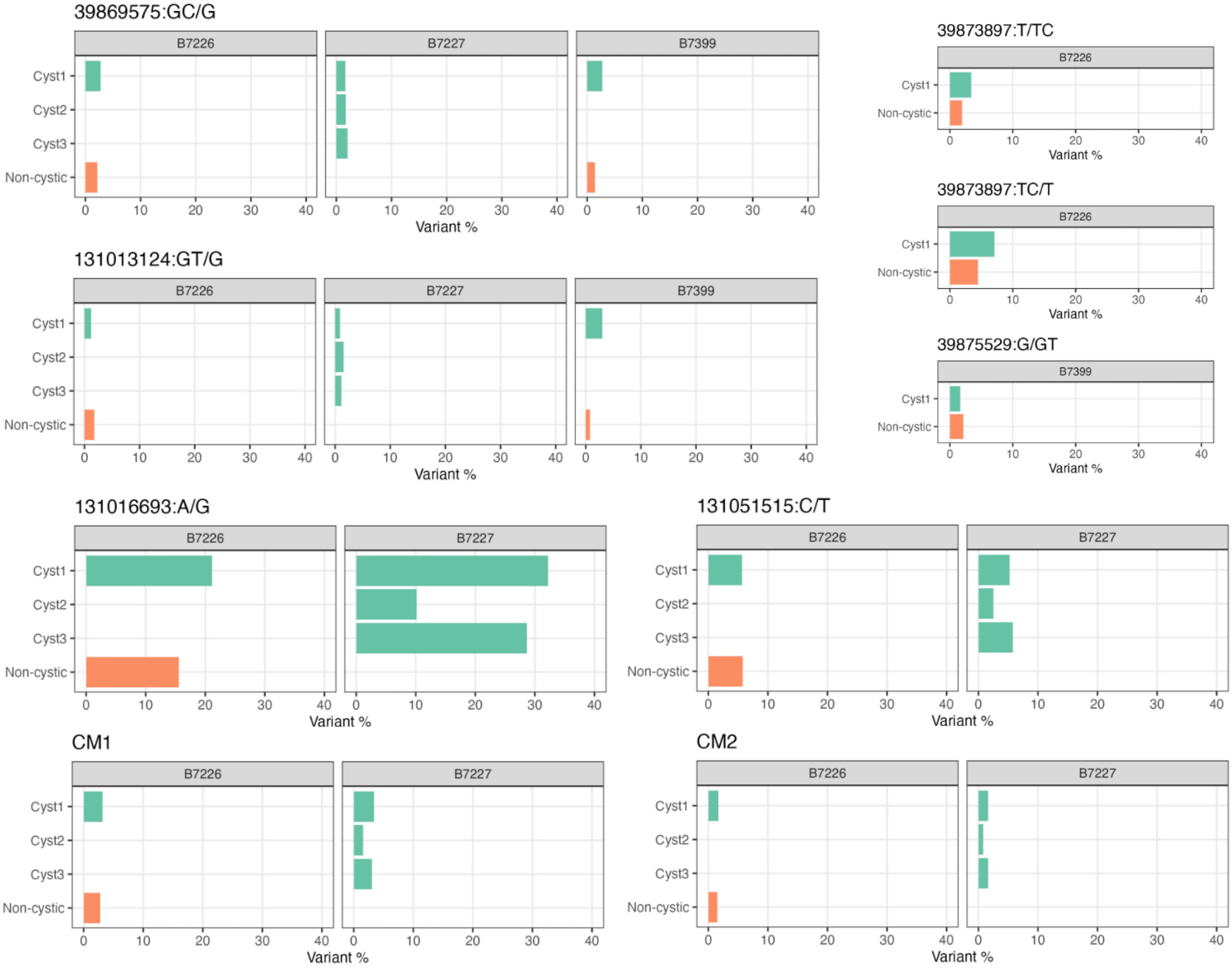


**Suppl. Fig. 10.** Bar plots of pathogenic or likely pathogenic variants showing percentage of cells with the short somatic variant or complex mutation pattern (CM) for each cyst or non-cystic sample across individual pigs.

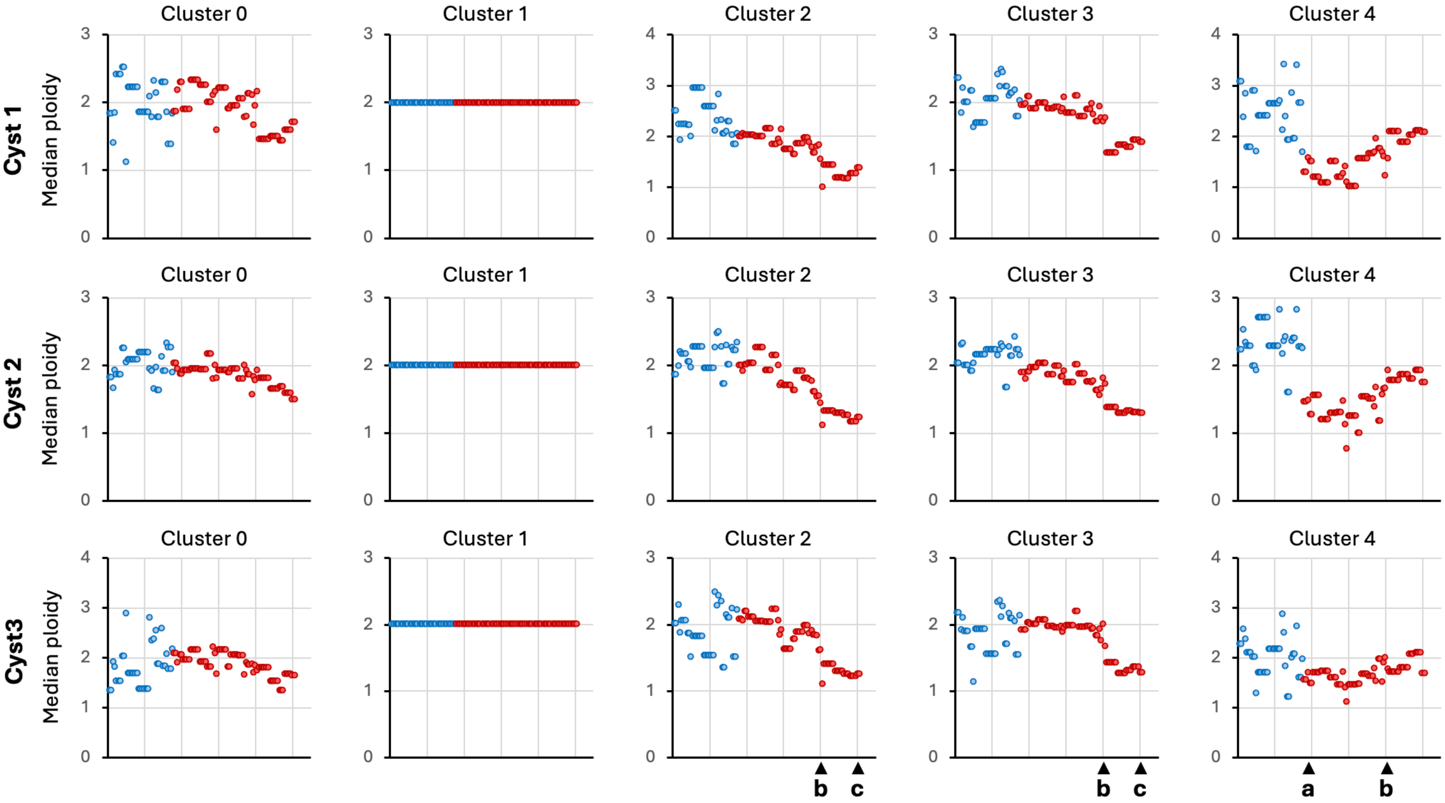


**Suppl. Fig. 11.** Ploidy analysis of three pig B7227 kidney cyst samples. For each sample, cluster 1 was the reference diploid sample. The horizontal axis represents chromosomal location along the *Pkd1* gene (chromosome 3, blue symbols) and *Pkd2* gene (chromosome 8, red symbols). Ploidy was calculated at the amplicon level but each data point on the plot represents a single variant (with multiple variants per amplicon). A median ploidy of 1 is indicative of deletion of one DNA copy in all cells of a cluster. Position markers (a, b, c) delineate the regions in *Pkd2* with loss of heterozygosity depicted in Suppl. Fig. 7.
